# MYC–PPRC1 axis drives ribosome biogenesis and cancer

**DOI:** 10.64898/2026.12.01.770473

**Authors:** Inderpreet Sur, Rong Yu, Norman Zielke, Jing Dong, Xiling Zhao, Margareta Kling Pilström, Kimmo Palin, Jian Yan, Markku Varjosalo, Jussi Taipale

**Author notes:** Equal contribution (Rong Yu, Norman Zielke).

## Abstract

MYC orchestrates diverse cellular pathways to drive malignant proliferation in more than 70% of all cancers. To identify MYC target genes critical for cancer development we systematically mutated their MYC-binding sites (E-boxes) across species. Here we show that disruption of E-boxes in *Drosophila melanogaster* gene *Spargel* (*Srl*) leads to stunted growth of adult flies, resembling a combination of *minute* Myc/ribosomal insufficiency and insulin/TOR loss phenotypes. Mutation of E-boxes in the mouse *Srl* ortholog, *Pprc1* also phenocopies *Myc* haploinsufficiency, significantly reducing intestinal tumor burden on *Apc^Min/+^* background. In both mouse intestinal stem cells and human cancer cells, transcriptional responses to *PPRC1* perturbation resemble those elicited by MYC inhibition, being predominantly characterized by downregulation of genes involved in ribosome biogenesis. Together, these findings establish a conserved MYC-PPRC1 regulatory axis, and reveal PPRC1 as a key downstream hub contributing to MYC-driven induction of ribosome biogenesis. The evolutionary conservation of this axis highlights PPRC1 as a potential target for chemotherapy and chemoprevention against MYC-driven cancers.

---

The MYC oncogene encodes a basic helix–loop–helix leucine zipper (bHLH-LZ) transcription factor that plays a central role in regulating cell growth, proliferation, metabolism, and differentiation^1,2^. MYC binds DNA as a heterodimer with its partner MAX at E-box motifs (consensus:CACGTG) to regulate the expression of many target genes in both normal and neoplastic cells. Since its discovery as the cellular homolog of the avian retroviral oncogene *v-myc*, MYC has emerged as one of the most potent and frequently deregulated drivers of human cancer. Aberrant MYC activation through gene amplification, chromosomal translocation, enhanced transcription, or increased protein stability occurs in more than 70% of human malignancies, underscoring its pervasive contribution to tumorigenesis^3–5^. Consistent with this, studies in mouse cancer models have shown that reducing MYC expression or activity through regulatory element deletion^6,7^, hypomorphic alleles^8^, conditional knockout^9^, or expression of dominant negative MYC^10–12^ (OMOMYC) suppresses tumorigenesis across multiple tumor types, including intestinal tumors, lung adenocarcinoma, pancreatic, skin and breast cancer. The central role of MYC in human tumorigenesis is underscored by the remarkable concentration of inherited cancer risk burden within the gene desert flanking MYC at chromosome 8q24. This ∼ 3 Mb region harbors numerous risk variants associated with a broad spectrum of malignancies. Functional analyses have shown that the variants affect transcription factor binding at MYC enhancers. The functional importance of this regulatory landscape for tumorigenesis is supported by studies in mice, in which deletion of individual or multiple *Myc* enhancer elements confers marked resistance to tumor development with little or no apparent impact on normal development or physiology (For review, see Ref.^13^). Together, these lines of evidence have firmly established a link between MYC expression level and inherited cancer susceptibility.

The central role of MYC in multiple different cancer types^14^ has made the MYC perhaps the most promising target for cancer therapy and chemoprevention for which no current approved drug exists. Because of lack of small molecule binding pockets, MYC itself has long been considered “undruggable”. We have shown previously that preventing MYC from controlling a single one of its downstream targets can block MYC induced growth in *Drosophila*^15^. These results suggest that instead of drugging MYC directly, or affecting its upstream regulators, it might also be possible to target critical downstream regulators of the MYC pathway.

Mutatation of Myc binding sites (E-boxes) in functionally conserved MYC targets in *Drosophila* revealed that induction of ribosome biogenesis by Myc is critical for its growth promoting activity^15^. Here, to determine the role of conserved Myc targets involved in metabolism and mitochondrial biogenesis, we similarly mutated E-boxes of Spargel (*Srl*), a gene that is homologous to a family of three human proteins involved in metabolism and mitochondrial biogenesis^16–18^. Its closest homolog is peroxisome proliferator activator receptor gamma coactivator related protein 1 (PPRC1), but *Srl* is also orthologous to peroxisome proliferator activator receptor gamma coactivator 1α (PPARGC1A) and 1β (PPARGC1B). Using CRISPR, we generated flies that carried mutations in two *Srl* promoter E-boxes that bound to Myc based on ChIP-seq (see **Methods**). The mutation reduced *Srl* expression in the wing imaginal discs and resulted in a stunted growth phenotype in both male and female adult flies. The *Srl* E-box mutant flies had short scutellar bristles, consistent with a MYC/Ribosomal insufficiency (*minute*) phenotype (**Fig. 1a**). The flies were also significantly smaller in size compared to their wildtype counterparts, reminiscent of the reduced body size seen flies with reduced insulin/TOR pathway activity (**Fig. 1a**; Refs.^19–23^). Whole-fly mass spectrometry of *Srl* E-box null flies (**Fig. 1**, and **Extended Data Figs. 1 and 2**) revealed that loss of the E-boxes resulted in a mitochondrial stress response, as indicated by upregulation of HSP60A (**Fig. 1b**). Likely due to compensation, mitochondrial translation was increased, whereas purine biosynthesis decreased (**Fig. 1c, d** and **Extended Data Fig. 2**). Similarly, downregulation of *Srl* using RNAi in wing discs resulted in increase of mitochondrial translation (**Fig. 1e**, **f**). These results indicate that in *Drosophila*, *Srl* links Myc to regulation of mitochondrial activity.

**Figure 1.**
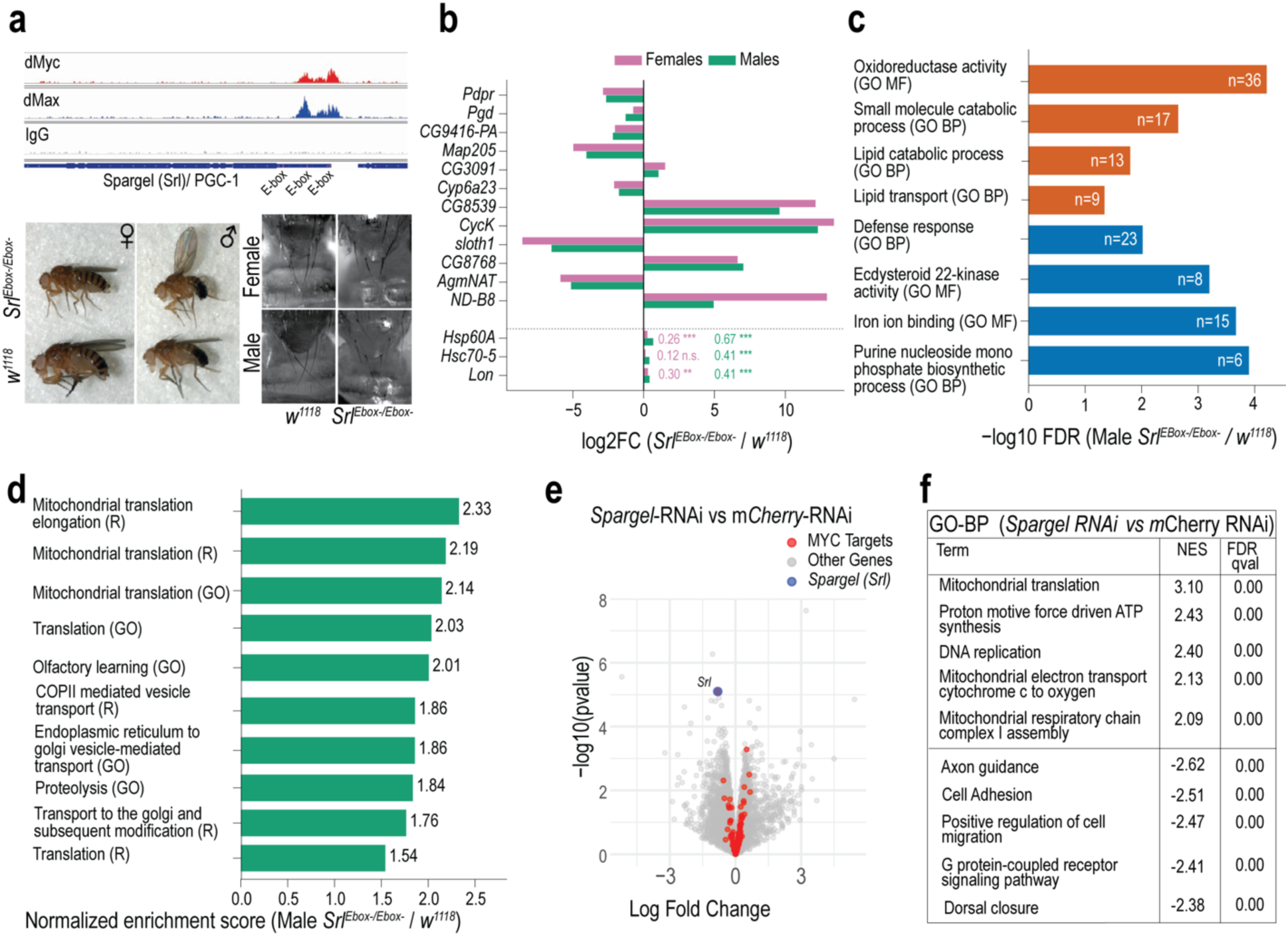
Mutations of E-boxes upstream of the *Drosophila melanogaster* gene Spargel (*Srl*) leads to delayed and stunted growth of adult flies. (a) top panel: ChIP-seq peaks showing binding of dMyc and dMax to E-boxes upstream of Spargel (*Srl*). bottom panel: brightfield images showing stunted growth and shortened bristles of adult E-box mutant flies compared to *w*^1118^. (b) Core proteomics signature of *Srl^Ebox−/Ebox−^* adult flies compared to *w*^1118^: log2 fold changes in females (pink) and males (green) for the 12 differentially expressed proteins with the smallest adjusted P values (above the dotted line) and for the mitochondrial stress markers Hsp60A, Hsc70-5 and Lon (below the dotted line; labels show log2FC and FDR significance: *** FDR < 0.001, ** FDR < 0.01, * FDR < 0.05, n.s. not significant) is shown. (c) Gene Ontology over-representation analysis of the shared hits (the 321 proteins significantly differentially abundant in both sexes), split by direction (orange, increased; blue, decreased); selected non-redundant terms shown. Bars, −log10 FDR; n, number of proteins per term. (d) Gene set enrichment analysis of the male *Srl^Ebox−/Ebox−^* vs *w*^1118^ comparison. Bars show normalized enrichment scores (NES) for all gene sets significant at FDR < 0.05 (R, Reactome; GO, Gene Ontology Biological Process); no gene set was significant in females. (e) Volcano plot of differentially expressed genes in wing imaginal discs of flies with RNAi mediated knockdown of Srl (UAS-*Srl*-RNAi) compared to control (UAS-m*Cherry* RNAi) showing a decrease in Srl expression in the UAS-Srl siRNA wing imaginal discs. (f) GSEA analysis (GO-BP) of wing imaginal disc RNA-seq data shows increased mitochondrial translation in flies with RNAi-mediated knockdown of *Srl* consistent with the MS data from adult flies. Five most significant pathways with a positive or negative NES are shown.

**Figure 2.**
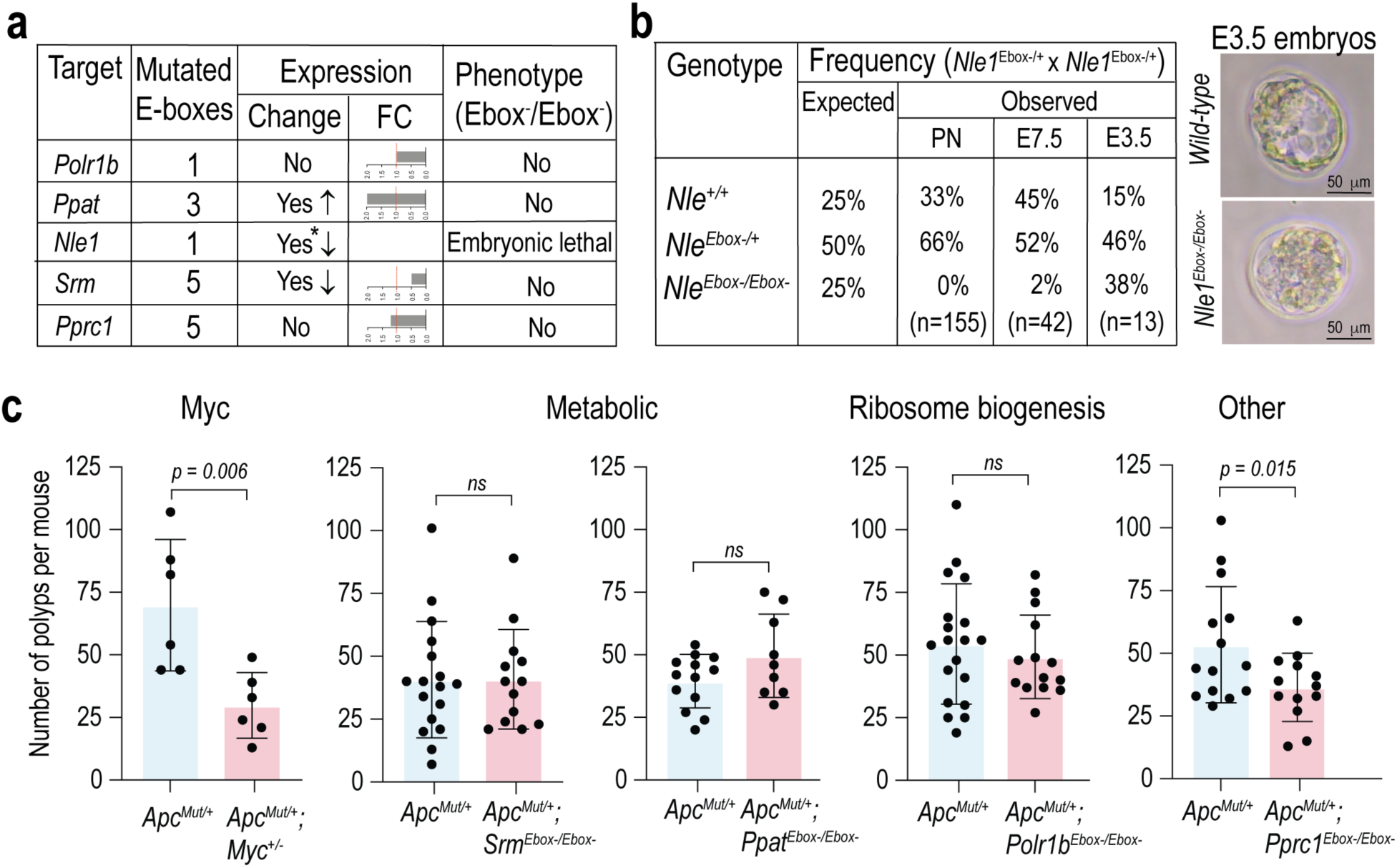
Mutation of E-boxes in *Pprc1*, the mouse ortholog of *Srl*, significantly reduces intestinal tumor burden in *Apc^Min/+^* mice. (**a)** Effects of E-box mutations in conserved MYC target genes (*Polr1b, Ppat, Nle1, Srm,* and *Pprc1*) on gene expression and normal development in mice. Fold change (FC) in gene expression (RT-qPCR) in mouse intestine is shown relative to wild-type controls (*Polr1b*: WT n=3; *Polr1b^Ebox−/Ebox−^* n=3; *Ppat*: WT n=3; *Ppat^Ebox−/Ebox−^* n=3; *Nle1*: * Allele specific expression was tested in heterozygous *Nle1^Ebox−/+^* (see Extended Data Fig. 4); *Srm*: WT n=2; *Srm^Ebox−/Ebox−^* n=2; *Pprc1*: WT n=3; *Pprc1^Ebox−/Ebox−^* n=3. The presence or absence of a phenotype in homozygous E-box mutant mice is indicated as “Yes” or “No,” respectively.With the exception of homozygous *Nle1* E-box mutants, which exhibit embryonic lethality, all other homozygous E-box mutant mice are phenotypically normal and fertile. (**b**) Nle1^Ebox−/Ebox−^ embryos appear morphologically normal at E3.5 (right panel) but fail to survive by E7.5 (left panel). (**c**) Effect of E-box mutations in selected MYC target genes on intestinal tumorigenesis in *Apc^Min/+^* mice is shown. *Myc^+/−^* mice were included as controls. *Pprc1^Ebox−/Ebox−^* mutant mice exhibit a significant reduction in intestinal tumor burden. Welch’s one tailed t-test was performed to assess statistical significance.

As *Drosophila* lifespan is short, and flies do not develop tumor types similar to those found in humans, we continued our analysis of the mouse *Srl* ortholog *Pprc1*, and a set of other conserved MYC targets in a mouse model of intestinal tumorigenesis. To more broadly understand the effect of regulation of the targets by MYC, we expanded the study to genes effecting MYC functions in mitochondria (*Pprc1*), ribosome biogenesis (*Polr1b*, *Nle1*), nucleotide synthesis (*Ppat*), and metabolism (*Srm*) (Extended Data Fig. 3). Apart from E-box mutation in the *Nle1* gene that was homozygous embryonic lethal between E3.5 and E7.5. (**Fig. 2a, b** and **Extended Data Fig. 4**), all other mutants were phenotypically normal as homozygotes.

We next examined the effect of the mutations of the E-boxes on the expression of the MYC targets in mouse intestine, which normally expresses high levels of MYC. RT-qPCR analysis of total RNA detected a 50% reduction of *Srm* levels due to the E-box mutation in *Srm^Ebox−/Ebox−^* (**Fig. 2a**). However, we did not observe decreased target expression in *Polr1b^Ebox−/Ebox−^*, *Ppat^Ebox−/Ebox−^*, and *Pprc1^Ebox−/Ebox−^* mice, possibly due to the fact that MYC is expressed only in stem and transit amplifying cell populations, whereas the genes themselves are more broadly expressed throughout the intestine. We have shown earlier that the level of MYC expression required for normal intestinal homeostasis is much lower than that required for tissue regeneration ^24^ or tumorigenesis^6^. Therefore, even when the E-box null mice appear normal, they might be resistant to tumorigenesis. To test this, we crossed the four viable E-box mutant mouse strains to *Apc^Min/+^* mice that spontaneously develop intestinal tumors. Results from our lab as well as others have shown that the tumors in *Apc^Min/+^* mice require MYC^7,25^. Reducing MYC levels either using a hypomorphic allele^8^ or deletion of *Myc* super-enhancer region^6,24^ results in mice being resistant to tumor development, so we expected that if we prevent regulation of a critical MYC target, we should observe lower burden of intestinal polyps in the mice. As a control, we used *Myc^+/−^* mice, which have previously been shown to have lower polyp burden on *Apc^Min/+^* background^9,26^.

No effect on tumorigenesis was seen with mutations to E-boxes of *Srm* and *Ppat,* and the minor effect on polyp burden in *Apc^Min/+^*;*Polr1b^Ebox−/Ebox−^* was not statistically significant (*p* < 0.24). However, mutation of E-boxes in the *Pprc1* gene resulted in a significant reduction of polyp number. While *Apc^Min/+^* mice developed 53 polyps on an average, the *Pprc1^Ebox−/Ebox−^* mice had much fewer polyps (average 36; *p* = 0.015). Compared with the more than 50% reduction in polyp number observed in *Apc^Min/+^; Myc^+/−^* mice (**Fig. 2c**), the effect of the *Pprc1* E-box mutation was more modest, possibly due to a baseline expression of PPRC1 that is not MYC dependent (see Ref.^15^).

To test this possibility, we generated a *Pprc1* null allele (**Fig. 3a**), which enabled us to decrease *Pprc1* activity further in animals heterozygous for *Pprc1* null and *Pprc1* E-box mutant alleles (*Pprc1^Ebox−/−^*). As expected, *Pprc1^+/−^* mice had a 50% reduction in *Pprc1* expression in the ileum (**Fig. 3b**). However, this reduction alone was not sufficient to impact normal proliferation (**Fig. 3c**) or polyp number in an *Apc^Min/+^* background (**Fig. 3d**). However, when we crossed these mice to *Pprc1^Ebox−^* mice to generate *Apc^Min/+^;Pprc1^Ebox−/−^* mice, they showed stronger resistance to *Apc^Min/+^* dependent tumorigenesis than that observed for Apc^Min/+^; *Pprc1^Ebox−/Ebox−^* mice. Similar analysis of *Apc^Min/+^*;*Polr1b^Ebox−/−^* mice (n = 19) resulted in much smaller effect on polyp number (24% reduction), and the decrease was barely significant (p < 0.047). Taken together, these results show that *Pprc1* is a MYC target that is critical for tumorigenesis.

**Figure 3.**
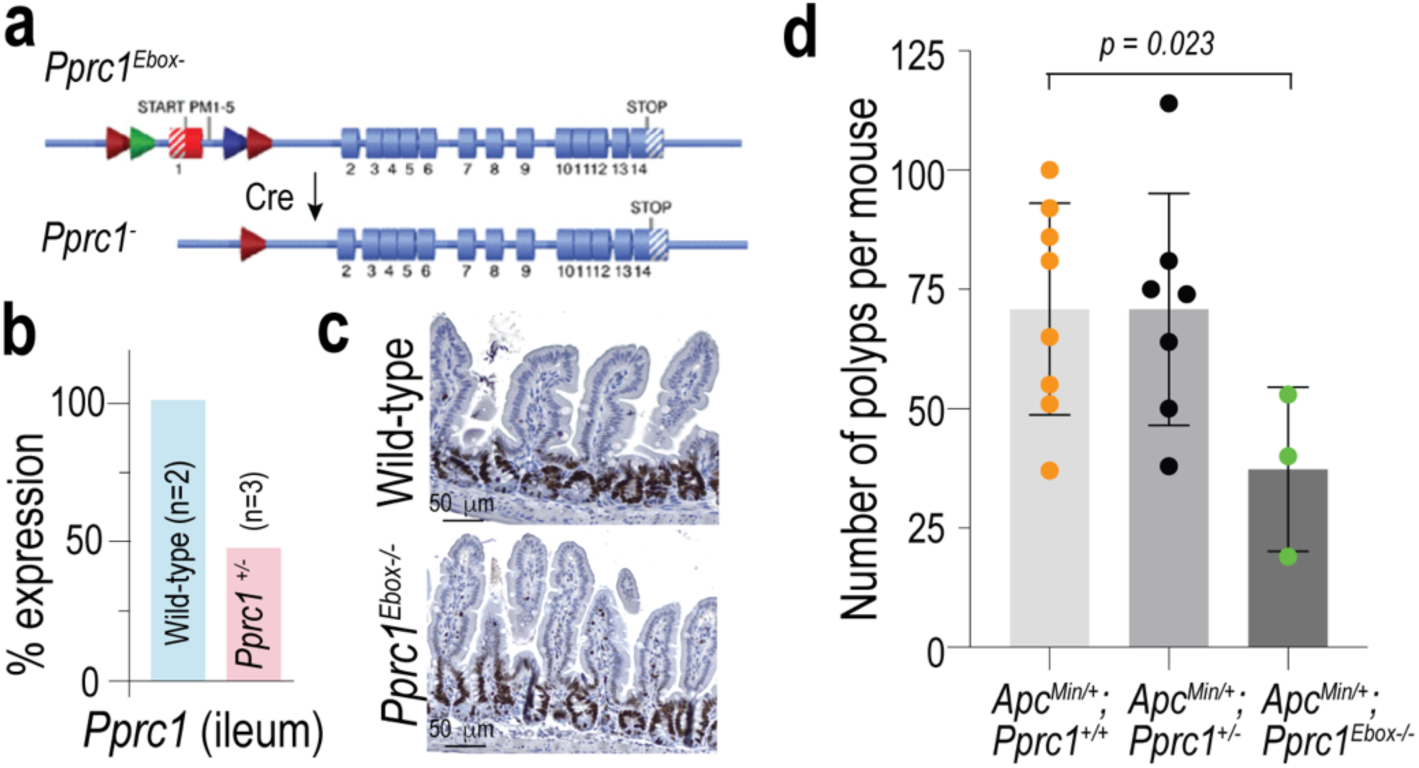
*Apc^Min/+^; Pprc1^Ebox−/−^* mice have a stronger resistance to tumor development compared to *Apc^Min/+^; Pprc1^Ebox−/Ebox−^* mice. (**a**) Schematic showing generation of the *Pprc1* null allele (*Pprc1^−^*). (**b**) RT-qPCR showing a 50% reduction in *Pprc1* expression in *Pprc1^+/−^* animals. (**c**) Ki-67 immunohistochemistry showing comparable proliferative potential of the *Pprc1^Ebox−/−^* and wild-type mice. However *Pprc1^Ebox−/−^* mice show increased intestinal tumor resistance in *Apc^Min/+^* genetic background compared to *Apc^Min/+^; Pprc1^Ebox−/Ebox−^* mice (see Fig. 2). Welch’s one tailed t-test was performed to assess statistical significance.

The biological function of PPRC1 has previously been thought to be related to mitochondrial biogenesis, and it has been reported to interact with nuclear respiratory factor 1 (NRF1), a critical transcription factor controlling expression of mitochondrial genes^27^. Since MYC is known to regulate several processes including mitochondrial biogenesis, PPRC1 could function as a MYC regulatory arm controlling energy metabolism, similar to how Srl appears to function in *Drosophila* (Refs.^16,18,28^, **Fig. 1**). To understand the role of PPRC1 and other conserved MYC targets in mediating MYC responses, we performed single-cell RNA-seq analysis in mouse ileum. Gene ontology analysis of intestinal stem cells from *Pprc1^Ebox−/Ebox−^* mice and wild type mice indeed revealed that *Pprc1* E-boxes were required for control of mitochondrial processes (**Supplementary Data 1**). Similarly to what we found in flies, aerobic respiration and oxidative phosphorylation were regulated in the E-box null intestine (**Supplementary Data 1**). However, the direction of the regulation was opposite to that observed in flies. Furthermore, a much stronger signal was observed for downregulation of ribonucleoprotein complex biogenesis (**Fig. 4**). As PPRC1 is only one of the three human homologues of Srl, these differences may represent specialization of the three mammalian members of the PPARG protein family. These results indicate that PPRC1 drives a part of the Myc transcriptional program in mouse stem cells. Importantly, the genes controlled via PPRC1 include central genes involved in core MYC activities of ribosome biogenesis and metabolism. Similar analysis of enterocytes, where *Myc* is not expressed, showed that the effect of the E-box deletion does not generally compromize expression of ribosomal proteins. Instead, the effect is specific for the stem cells that express high levels of *Myc*. These results indicate that genetically, *Pprc1* acts downstream or at the level of *Myc*.

**Figure 4.**
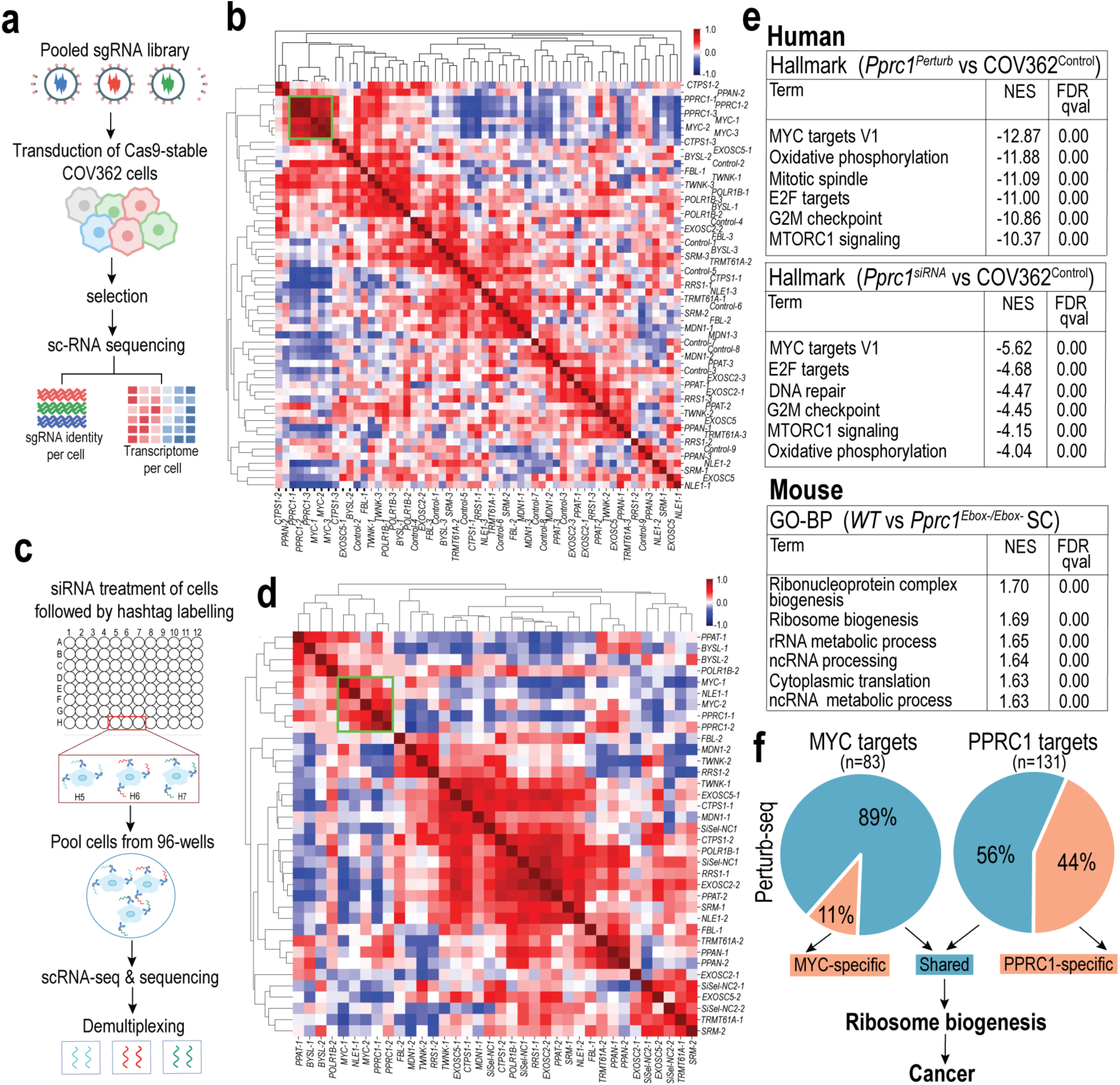
Pprc1 drives part of the MYC transcriptional program that converges on ribosome biogenesis across species. (**a**) outline of the perturb-seq pipeline (**b**) clustering analysis shows that transcriptinal profiles after *MYC* and *PPRC1* perturbation cluster together. Marked by green rectangle. Three sgRNAs per gene were used. COV362^Control^ are cells with transduction of control gRNAs that cut within intergenic regions (**c**) Pipeline for siRNA treatment followed by cell-hashing and scRNA-seq. COV362 ^Control^ are cells treated with control siRNAs from Thermofisher (SiSel_NC1 or SiSel_NC2) (**d**) Clustering analysis shows that transcriptional profiles after siRNA mediated knock-down of *MYC* and *PPRC1* cluster together (marked by green rectangle). (**e**) GSEA showing PPRC1 alteration affects MYC target expression with prominent effect on ribosome biogenesis in both humans and mice. (**f**) Model showing central role of MYC and PPRC1 in driving ribosome biogenesis in cancer. Significant (*p* < 0.05) differentially expressed genes from Perturb-seq data after MYC or PPRC1 perturbation were used to make Venn digram (see **Supplementary Data 2**). Shared genes primarily function in ribosome biogenesis. SC: intestinal stem cells.

To determine whether PPRC1 is also important in human cells, we performed single-cell RNA interference (RNAi) and CRISPR followed by RNA-seq (RNAi-scRNA-seq and perturb-seq, respectively) analyses in human cancer cells. To detect activity of MYC targets that would be active across cancer types and species, we selected human ovarian cancer cell line COV362 for these analyses. Clustering analysis of both the RNAi-scRNA-seq and perturb-seq data across all of the tested MYC target genes revealed that PPRC1 loss and MYC loss resulted in similar expression profiles (**Fig. 4a-d**). More detailed analysis (**Fig. 4e, f**) confirmed that a subset of MYC targets were regulated by PPRC1. These results indicate that MYC does not control all of its downstream targets directly; instead, a large number of core MYC targets are indirectly controlled by PPRC1. The PPRC1 dependent targets were enriched in ribosomal proteins (**Fig. 4f**; **Supplementary Data 2**), with the most enriched Hallmarks gene set being MYC targets v1 (**Fig. 4e**). Unlike what was observed in Srl E-box null flies and Pprc1 E-box null mice, MYC itself was not downregulated by loss of PPRC1, ruling out a mechanism where PPRC1 would act upstream of Myc. Furthermore, some MYC targets were independent of PPRC1 (**Fig. 4f**; **Supplementary Data 2**), indicating that PPRC1 loss does not result in complete loss of MYC function. Taken together, our results indicate that Srl/PPRC1 acts downstream of MYC to drive a subset of the MYC transcriptional programme in flies, mice and humans.

## Discussion

Here we show that PPRC1 is a novel, critical downstream mediator of the MYC transcriptional program. In human cells, PPRC1 is required for regulation of a large subset of all MYC targets. Its effects are particularly focused on the ribosomal biogenesis program driven by MYC, which has earlier been shown to be required for regulation of growth by Myc in *Drosophila*^15^. PPRC1 also contributes to regulation of mitochondria, but this function appears to be less pronounced in mice and humans, compared to *Drosophila*. These results suggest that the three human homologues of Srl, PPARGC1a, PPARGC1b and PPRC1 (for review see Refs.^27,29^) may have diverged in their biological functions, with PPRC1 retaining the role of a critical MYC downstream effector.

Importantly, loss of regulation of *Pprc1* by MYC protects mice from intestinal tumorigenesis induced by the loss of the Apc tumor suppressor. Earlier work has shown that Myc is critically important for driving tumorigenesis in this model^6,25,30^. We now show here that *Pprc1* is necessary for the full effect of MYC. We also establish here that Pprc1 acts mechanistically downstream of Myc. Based on DepMap analysis^31^, PPRC1 appears to be linked to the TOR pathway, as its negative co-dependencies include the two TOR pathway tumor suppressors TSC1 and TSC2, whereas its positive co-dependencies include MTOR and LARP1. LARP1 is a mRNA binding protein that binds to the 5’TOP motif, increasing translation of many genes linked to protein synthesis. However, prior evidence indicates that the PPARG family of proteins are located in the nucleus^27,32^, and our results also clearly show that PPRC1 controls expression of genes at the mRNA level. Previously, the PPARG family has been thought to act as transcriptional co-factors. Our evidence is, however, not consistent with PPRC1 acting as an obligate MYC cofactor, as only a subset of the MYC targets are controlled by PPRC1. This conundrum is resolved in the accompanying preprint, where Sabath, Vojtek, Nemčko *et al* (bioRxiv 2026) show that PPRC1 binds to nascent RNA and acts sequence-specifically to increase transcription of TCT promoter driven genes, which includes many ribosomal protein genes. The link to TOR is also explained by their model, as most TCT promoter driven genes also contain the 5’TOP motif that enables TOR pathway to affects their translation rate.

Identification of a central downstream target of MYC is potentially very important for cancer treatment and prevention. In addition, lower expression of Myc is linked to extended lifespan in mice^33^. These results suggest that targeting PPRC1 could have many important uses in cancer treatment, cancer prevention and even in extension of human healthspan more generally.

## Methods

### Cell lines and cell culture

Ovarian cancer line COV362 (Sigma-Aldrich) was cultured in Dulbecco’s Modified Eagle’s Medium (Gibco # 61965) supplemented with 10% fetal bovine serum (FBS, Thermo Fisher Scientific) and 1% Penicillin-streptomycin antibiotics (Thermo Fisher Scientific). Cells were cultured at 37°C under 5% CO2 and were Mycoplasma-free.

### Animals

Mice: All mouse lines were housed at Karolinska Institutet, except for Nle1^Ebox−/+^ mice, that were were also kept at the animal facility at School of Medicine, Northwest University (Xi’an, China). All mice were kept on a 12:12 h light cycle in standard housing conditions and provided with food and water ad libitum. Genotyping of mice was done with PCR and the primers used are shown in Extended Data Table 1. Polyps were counted at 3 months of age for *Myc^+/−^* and *Pprc1^Ebox−/−^* experiments and at 4 months of age for all other experiments, with age-matched *Apc^Min/+^* as controls used in each case. Animal experiments were done in accordance with the regulations and with approval of the local ethical committee (Stockholms djurförsöksetiska nämnd in Sweden (ethical permits 666-2025 and 6596-2020), and ethical permit approval number. NWU-IACUC-20261003M of Institutional Animal Careand Use Committee of Northwest University in Xi’an, China.

Drosophila: Flies were raised on a standard molasses cornmeal medium. All fly crosses were performed according to standard procedures and maintained at 25°C in 40% humidity, unless stated otherwise.

### CRISPR/Cas9-mediated gene editing in *Drosophila melanogaster*

The E-Box deletions in *Drosophila Srl* were generated according to ^15^ using the oligonucleotides: F:5’tatataggaaagatatccgggtgaacttcGCGGTCCACGTGAACAAATTTgttttagagctagaaatagcaag-3’ R: 5’-attttaacttgctatttctagctctaaaacCACAACGACGATGGCGGAAACgacgttaaattgaaaataggtc-3’

The Guide-RNAs (gRNAs, capital letters in the sequence above) were designed with the *CRISPOR gRNA selection webtool* (http://crispor.org) ^34^ and cloned into pCFD4-U6-1_U6-3 tandom ^35^ using Gibson Assembly Master Mix (NEB) for ligation-free cloning. The pUC57-based homology-directed repair (HR) donor vectors containing the LexO sequence (CTGTATATATATACAG) in the positions of the deleted E-boxes and 1-kb homology arms ^36^ were generated by gene synthesis (GenScript). The gRNA and HR-donor plasmids were co-injected by *GenetiVision* into *w; PBac[vas-Cas9]VK37/PBac[vas-Cas]VK37; +/+* flies (BL#56552).

For genotyping (also see http://www.CRISPRflydesign.org/t7-endo-i-assay/) the resulting G0 flies were crossed twice with *w*^1118^*, If/CyO, wg-lacZ; MKRS/TM6B*. The founder males of the second cross were transferred to 96-well plates and lysed with microLYSIS-PLUS (Cambio) according to the manufacturer’s protocol. 1μl of each lysate was used as a PCR template to amplify 600-800 bp fragments around the edited E-box using the Q5 High-Fidelity 2X Master Mix (NEB). The resulting PCR products were purified in 96-well plates using the AmpliClean DNA Cleanup Kit (Nimagen) according to the manufacturer’s instructions. 17μl of the purified PCR products were then supplemented with 2μl NEBuffer2 and hybridised in a thermocycler using the following program : 5min, 95°C; ramp down to 85°C at −2°C/s; ramp down to 25°C, at −0.1°C/s; hold at 4°C. Afterwards, 1 μl (10U) of T7 endonuclease (NEB) was added to the hybridised PCR products and incubated for 15min at 37°C. The reaction was then stopped by adding 2μl of 0.25M EDTA and analyzed with the Fragment Analyzer 5200 (Agilent) capillary electrophoresis instrument and the CRISPR Discovery Gel Kit (Agilent). To verify that the E-box was successfully replaced by the LexO site, the uncut PCR products of animals that showed a clear band-shift were subcloned into pCR-Blunt II-TOPO (Thermo Fisher) and sequenced with SP6 primers.

### Whole genome sequencing of edited fly lines

To confirm that the mutations affected the correct locus in the intended way, and were not the result of a complex genomic rearrangement, a DNA library was generated from 300 ng of genomic DNA using Kapa HyperPlus library preparation kit (Roche) according to manufacturers instructions. The library was then subjected to whole-genome sequencing using Illumina HiSeq4000 with 150 bp paired-end reads. The reads were mapped to the *Drosophila* genome (Dmel_Release_6) and the correct structure of the locus was then confirmed manually.

### RNA-seq on wing imaginal discs

Conditional expression of UAS-Srl-RNAi (TRiP.HMS00857; BL#33915) or UAS-mCherry-RNAi (VALIUM20-mCherry.RNAi; BL#35783) in the wing pouch was achieved using *nub*-Gal4 in combination with the TARGET system ^37^. Eggs were collected in bottles over a 10h period at 18°C and incubated at this permissive temperature for Gal80^TS^ for 4 days. The bottles were then transferred to 29°C, the restrictive temperature for Gal80^TS^, for 2 days to induce expression of the UAS transgenes. For each genotype, five biological replicates, each consisting of 60 wing discs, were dissected from wandering-stage larvae. The dissected tissues were immediately transferred to lysis buffer (Buffer RLT, Qiagen) supplemented with β-mercaptoethanol (1:100) and stored at −80°C until further processing.

Total RNA was isolated from each sample using the *RNeasy Mini Kit* (Qiagen) according to the manufacturer’s instructions. RNA concentration was subsequently measured using a Qubit 3.0 Fluorometer and the Qubit RNA BR Assay Kit (Thermo Fisher Scientific). RNA-seq libraries were generated with the *NEBNext Ultra II Directional RNA Library Prep* (NEB). Sequencing was performed on an *Illumina NextSeq500* instrument using *NextSeq High Output 1×75bp* kit (Ilumina).

### Imaging

For imaging adult scutellar bristles, 5-day-old male and female flies were snap-frozen in liquid nitrogen. The wings and legs were removed by dissection, and the flies were pinned onto a white surface. Z-stack images were acquired using a *Leica THUNDER Imager Model Organism* and merged using the *Extended Focus* module in *Leica Application Suite X* (LAS X). Final image processing was performed using *Adobe Photoshop 2026*.

### Immunohistochemistry

PFA-fixed and paraffin-embedded (FFPE) tissues were sectioned at 5 micron thickness and subjected to immunohistochemistry using standard methods. Antigen retrieval was done by boiling in 10 mM citrate buffer, pH 6.0 in microwave for 20 minutes. Primary antibody against proliferative marker Ki-67 was purchased from Abcam (# ab16667) and used at 1:200 dilution.

### Chromatin immunoprecipitation followed by sequencing (ChIP-seq)

ChIP-seq datasets generated in Drosophila S2 cells was described in ^15^. To identify conserved MYC-bound E-boxes in mouse, publicly available MYC ChIP-seq data from mouse CH12.LX B-cell lymphoma cells were retrieved from the ENCODE database (accession: ENCSR000ERN)

### RT-qPCR

Approximately 1 cm of the mouse intestine was cut into small pieces and stored in RNAlater/RNAProtect (QIAGEN). RNA was prepared using a combination of TRIzol (Ambion) and RNeasy Mini Kit (QIAGEN). cDNA was synthesized from 1 μg of total RNA using High Capacity cDNA Reverse Transcription Kit (Applied Biosystems). qPCR was performed using SYBR Green Master Mix (Thermo Fisher Scientific) on a LightCycler 480 instrument (Roche) or StepOnePlus Real-Time PCR system (Applied Biosystems). Primers for *Myc* and *β-Actin* were as described previously ^6^. PrimeTime®qPCR Primers from IDT were used for *Pprc1*: Mm.PT.58.23730952 and *Srm*: Mm.PT.58.30620378). For Primer sequence see Extended Data Table 1.

### scRNA-seq of mouse intestinal crypts

Crypts were isolated from ileums of *Pprc1^Ebox−/Ebox−^* mice and processed for scRNA-seq as described previously ^24^. Briefly crypts were isolated from ileum and single-cell suspensions of FACS-sorted 7AAD^−^ (Life Technologies), CD45^−^ (eBioscience), CD31^−^ (eBioscience), TER-119^−^ (eBioscience), and EpCAM^+^ (eBioscience) cells were run on a 10x Chromium controller using the Chromium Next GEM Single Cell 3′ kit v3.1 (catalog nr: PN-1000268) and according to the manufacturer’s protocol (10x Genomics). Libraries were sequenced on Illumina sequencing platform NextSeq 2000. WT data was that generated in our previous study ^24^.

### Perturb-seq

Generation of stable Cas9 expressing cell lines: pLenti-Cas9-T2A-Blast-BFP (Addgene #196714) was packaged into lentivirus in HEK-293T (ATCC) using plasmids psPAX2 (Addgene #12260, a gift from Didier Trono) and pCMV-VSV-G (Addgene #8454, a gift from Bob Weinberg). The virus-containing supernatant was concentrated 40-fold with Lenti-X concentrator (Takara), aliquoted and stored in liquid nitrogen. Target cells were transduced with pLenti-Cas9-T2A-Blast-BFP, and stable single cell derived, BFP positive clones were expanded. Cas9 activity in these clones was tested assessed by FACS in an editing reporter system (Addgene #67981; #67982) expressing mCherry-T2A-GFP and a guide targeting GFP. Editing efficiency was assessed by FACS.

The custom guide library was synthesized as 79 bp long oligos (IDT), double stranded using a reverse primer (Ultramer_RSL) containing random sequence labels (Schmierer et al 2017) and amplified with primers ds_fw and ds_rev. The insert was gel purified and cloned by Gibson assembly into pLentiCRISPR_mCherry (Addgene #229078) digested with BsmBI. The cloned guide cassettes were amplified by PCR and sequenced by NGS to confirm guide representation. Packaging into lentivirus was as described above. The functional titer of the library virus was estimated by assessing the percentage of mCherry-positive cells after transduction with serial dilutions of virus. Cas9-BFP expressing cells were transduced with the library virus in duplicate at an MOI < 0.2 in the presence of 4 µg/ml polybrene. mCherry positive cells with low expression (these should be enriched for single copy integrants) were sorted and processed for scRNA-Seq.

### siRNA treatment combined with cell-hashing and scRNA-seq (RNAi-scRNA-seq)

10,000 cells were seeded per well in a 96-well plate. After 24 hrs of culture the cells were treated with siRNA (# Thermo fisher scientific). 2 siRNAs per gene were used. After 48hrs of siRNA treatment cells in different wells were incubated with distinct oligo-conjugated antibodies (Hash tags) ^38^. Cells were then trypsinized and pooled. Single cell suspension was then run on a 10x chromium instrument.

### Protein extraction and digestion

For proteomics studies, embryos from *Srl^Ebox−^/CyO, act-GFP* flies were collected for 24h and grown for 10 days at 25°C. After hatching, homozygous *Srl*^Ebox−/Ebox−^ males and females were selected and aged for 5 days at 25°C. 30 flies per genotype were then snap frozen in 2ml tubes with 1,4 mm ceramic beads (fisherbrand Cat# 15555799). Whole flies were homogenized in 500 µl lysis buffer (1% sodium deoxycholate, 8 M urea, 0.1 M ammonium bicarbonate) using a Precellys 24 homogenizer (5,000 rpm, 3 × 10 s). Protein concentration was determined by BCA assay, and 20 µg of protein per sample was reduced with 5 mM TCEP and alkylated with 50 mM iodoacetamide for 30 min at room temperature in the dark. Proteins were first digested with Lys-C (1:50 enzyme-to-protein ratio, overnight, room temperature, ∼4 M urea), then diluted to <2 M urea and digested with trypsin (1:50, overnight, 37 °C). Peptides were desalted on C18 StageTips, and 10 µl was loaded onto Evotips according to the manufacturer’s instructions.

### LC–MS/MS acquisition

Peptides were separated on an Evosep One liquid chromatography system using the 60 samples-per-day (60 SPD) method with an 8 cm × 150 µm Endurance column maintained at 40 °C, coupled via an EASY-Spray source to an Orbitrap Astral mass spectrometer (Thermo Fisher Scientific). MS1 spectra were acquired at a resolution of 240,000 over m/z 380–980 (RF lens 40%, AGC target 500%, maximum injection time 5 ms). Data-independent acquisition (DIA) MS/MS spectra were acquired with 2 Th isolation windows over m/z 150–2000 (AGC target 500%, HCD normalized collision energy 25%). Instrument control software was Xcalibur 4.7.102.25. Each biological sample was measured in three technical replicates (36 LC–MS runs in total; acquisition of 2026-10-05).

### Data processing

RNA-seq data from *Drosophila* wing imaginal discs was processed using the Galaxy bioinformatics platform. Sequencing reads were aligned to the *Drosophila melanogaster* reference genome (dm6) using HISAT2 (version 2.2.1). Gene-level read counts were generated using featureCounts (version 2.2.1) with the *Drosophila Melanogaster* gene annotation file (dm6.ensGene.gtf).

Pre-processing of scRNA-seq data of mouse intestinal crypts was performed as described previously^24^. For scRNA-seq combined with cell hashing for siRNA treated COV362 cell, the gene expression and hashtag libraries were prepared, sequenced and demultiplexed as described before^38^. For Perturb-seq, Sequencing data were processed using Cell Ranger (v9.0.0; 10x Genomics). Quality control (QC) of the Cell Ranger output was performed as previously described ^24^. Cells were annotated based on their assigned CRISPR guides. Target genes were identified from the guide identifiers and mapped to the experimental design to assign perturbation groups. Raw gene expression counts were retained for downstream analysis. Single-cell gene expression data from both Perturb-seq and siRNA experiments were analyzed using single-cell variational inference (scVI; v0.16.4; Ref. ^39^). Raw gene expression count matrices from all cells were used to train scVI models and obtain low-dimensional latent representations. For the siRNA dataset, data from four independent experiments were combined, with experimental identity included as a batch covariate to account for batch effects. For the Perturb-seq dataset, no batch covariate was specified. Both models were configured with two hidden layers and a 20-dimensional latent space and trained for up to 300 epochs using GPU acceleration, with a random seed of 2024.

DIA data processing: Raw files were processed with DIA-NN 2.6.0 (Academia) using an in silico predicted spectral library generated from the UniProt *Drosphila melanogaster* reference proteome (downloaded 2025-11-19; 21,999 entries; library: 21,941 proteins, 14,330 genes). Search settings were: tryptic cleavage at K*/R* with up to 2 missed cleavages; peptide length 7– 30 amino acids; precursor m/z 380–980 with charge states 2–5; fragment m/z 150–2000; N-terminal methionine excision; cysteine carbamidomethylation as a fixed modification; variable modifications methionine oxidation (UniMod:35), asparagine/glutamine deamidation (UniMod:7), and serine/threonine/tyrosine phosphorylation (UniMod:21), with a maximum of 1 variable modification per peptide; mass accuracy 15 ppm (MS2) and 10 ppm (MS1); precursor q-value threshold 1%. Match-between-runs was enabled (two-pass analysis), and quantification used QuantUMS with RT-dependent cross-run normalization. Protein-group inference was performed at level 1 (--pg-level 1), with peptidoform scoring and RT profiling enabled.

### Statistical analysis

Welch’s one tailed t-test was performed to assess statistical significance of decrease of polyp numbers in Apc null mice. For RNA-seq, differential gene expression analysis was performed in R (version 4.3.2) using the limma-voom framework (limma version 3.58.1 and edgeR version 4.0.16). Normalization across samples was performed using the trimmed mean of M-values (TMM) method. Genes with expression levels below 1 count per million (CPM) in all samples were excluded from further analysis. Differential gene expression between UAS-Spargel-RNAi and UAS-mCherry-RNAi samples was assessed using linear modeling and empirical Bayes moderation. P-values were adjusted for multiple testing using the Benjamini–Hochberg method. Differential gene expression analysis of scRNA-seq of mouse intestinal crypts was done as previously described^24^.

For both Perturb-seq and siRNA datasets, cells belonging to the MYC_targets and Negative_control groups were selected following scVI analysis. Negative control cells for siRNA dataset were cells treated with control siRNA’s from ThermoFisher (SiSel_NC1 or SiSel_NC2) and for Perturb-seq dataset were cells with transduction of gRNA that cut within intergenic regions. The scVI latent representations were averaged across cells assigned to each individual CRISPR guide or siRNA. Pairwise Pearson correlation coefficients were calculated between the resulting perturbation-level profiles. Hierarchical clustering was performed using Pearson correlation as the distance metric and average linkage. Correlation heatmaps were generated for all selected perturbations and for a subset of target genes of interest.

The DIA mass spectrometry data was performed in R 4.4.2. All 36 runs passed run-level quality control (59,637–74,439 identified precursors per run). Protein-group quantities from the DIA-NN protein-group matrix were log2-transformed, and technical replicates were aggregated by the median, yielding 12 biological samples × 8,623 protein groups (overall missingness 7.8%). Protein groups detected in at least 50% of samples in at least one genotype × sex group were retained for testing (8,567 of 8,623). Remaining missing values were imputed using the MinProb method, and sample intensities were median-centered. Differential abundance was tested with a single limma model (limma 3.62.1) using a four-level genotype × sex factor, with DEqMS variance correction (DEqMS 1.24.0) based on the number of quantified precursors per protein group (median 5 precursors per protein). Five contrasts were evaluated from the same fit: *Srl*^Ebox−/Ebox−^ vs *w*^1118^ in females, *Srl*^Ebox−/Ebox−^ vs *w*^1118^ in males, the genotype × sex interaction, female vs male in *w*^1118^ (as a quality-control reference for sex effects), and female vs male in the *Srl*^Ebox−/Ebox−^ background. Proteins were considered significantly differentially abundant at Benjamini–Hochberg FDR < 0.05 and |log2 fold change| > log2(1.5).

### Gene set enrichment analysis (GSEA)

For transcriptome data GSEA was performed using the Python package GSEApy to identify enriched biological pathways in control cells and in cells with *Pprc1* modulation (in *Drosophila*, mouse and COV362). Genes were ranked based on the direction of log fold change (logFC) and the statistical significance of differential expression using the metric: *R_i_* = sgn(log_2_ *FC_i_*) × [−log_10_(*p_adj,i_*)]. Where R_i_ is the ranking score for gene_i_, log_2_ FC_i_ is the log₂ fold change in expression for gene_i_, (p_adj_, i) is the multiple-testing-adjusted P value for gene_i_, sgn is the sign function, assigning positive scores to upregulated genes and negative scores to downregulated genes. Genes with missing values were excluded. Pre-ranked GSEA was performed using MSigDB Hallmark (v2025.1) and Gene Ontology Biological Process (GO:BP), gene sets. Enrichment analysis was conducted with 1,000 permutations, restricting gene set sizes to 15–500 genes and using a fixed random seed (42) for reproducibility. Enrichment results were evaluated using normalized enrichment scores (NES) and false discovery rate (FDR)-adjusted q-values.

For proteomics data GSEA was performed with fgsea 1.32.2 using the DEqMS t-statistic as the ranking metric, and over-representation analysis (ORA) was performed with clusterProfiler 4.14.0 against a background of the 8,231 tested genes. Gene sets comprised MSigDB Hallmark and Reactome collections (ortholog-mapped to fly; msigdbr 26.1.1) and native Gene Ontology Biological Process annotations (org.Dm.eg.db 3.20.0). In addition, dedicated per-database ORA of the significantly differentially abundant proteins (separately for the female, male, and genotype × sex interaction contrasts, split by direction, and for the shared hits, i.e. proteins significant in both sexes with concordant direction) was performed against native fly Gene Ontology Biological Process, Molecular Function and Cellular Component annotations (org.Dm.eg.db), KEGG pathways (Drosophila melanogaster, organism code dme, via the KEGG REST API), native fly Reactome pathways (ReactomePA 1.50.0), and MSigDB Hallmark sets, with Benjamini–Hochberg correction applied within each database (background: 8,231 tested gene symbols; 7,216 Entrez-mapped genes for KEGG and Reactome). Heatmaps were generated with ComplexHeatmap 2.22.0. The random seed was fixed at 42 for all stochastic steps.

### DepMap analysis

Dependency Map (DepMap) analysis was performed using Depmap version 26Q3, based on the top 100 dependencies of PPRC1.

## Data availability

The scRNA-seq and bulk RNA-seq datasets generated during this study will be deposited in the NCBI Gene Expression Omnibus (GEO).

## Acknowledgements

We thank Dr. Ekaterina Morgunova for critical comments on the manuscript, and Prof. Anu Suomalainen for access to her *Drosopihila* lab. Part of this work was carried out by the SciLifeLab CRISPR Functional Genomics unit at Karolinska Institutet. We acknowledge support from the National Genomics Infrastructure, and the National Academic Infrastructure for Supercomputing in Sweden (NAISS), FENO core facility at KI for tissue embedding and sectioning. Proteomics was carried out at the Helsinki Proteomics Center, supported by Biocenter Finland and HiLIFE Research Infrastructures. We also wish to thank Dr. Wenteng He for help with isolation of E3.5 embryos.

## Author contribution

Conceptualization: J.T. Supervision: J.T., I.S., J.Y. Experimental design: J.T., I.S., J.Y., N.Z., M.V. Experimental, practical: I.S., R.Y., N.Z.,J.D., X.Z., M.K.P., M.V. Data analysis: I.S., R.Y., N.Z., J.D., X.Z., K.P., J.Y., M.V., J.T. Manuscript writing, original draft: I.S., J.T., Manuscript writing, editing and review: I.S., R.Y., N.Z.,J.D., X.Z., M.K.P., K.P., J.Y., M.V. and J.T.

---

**Extended Data Fig.1.**
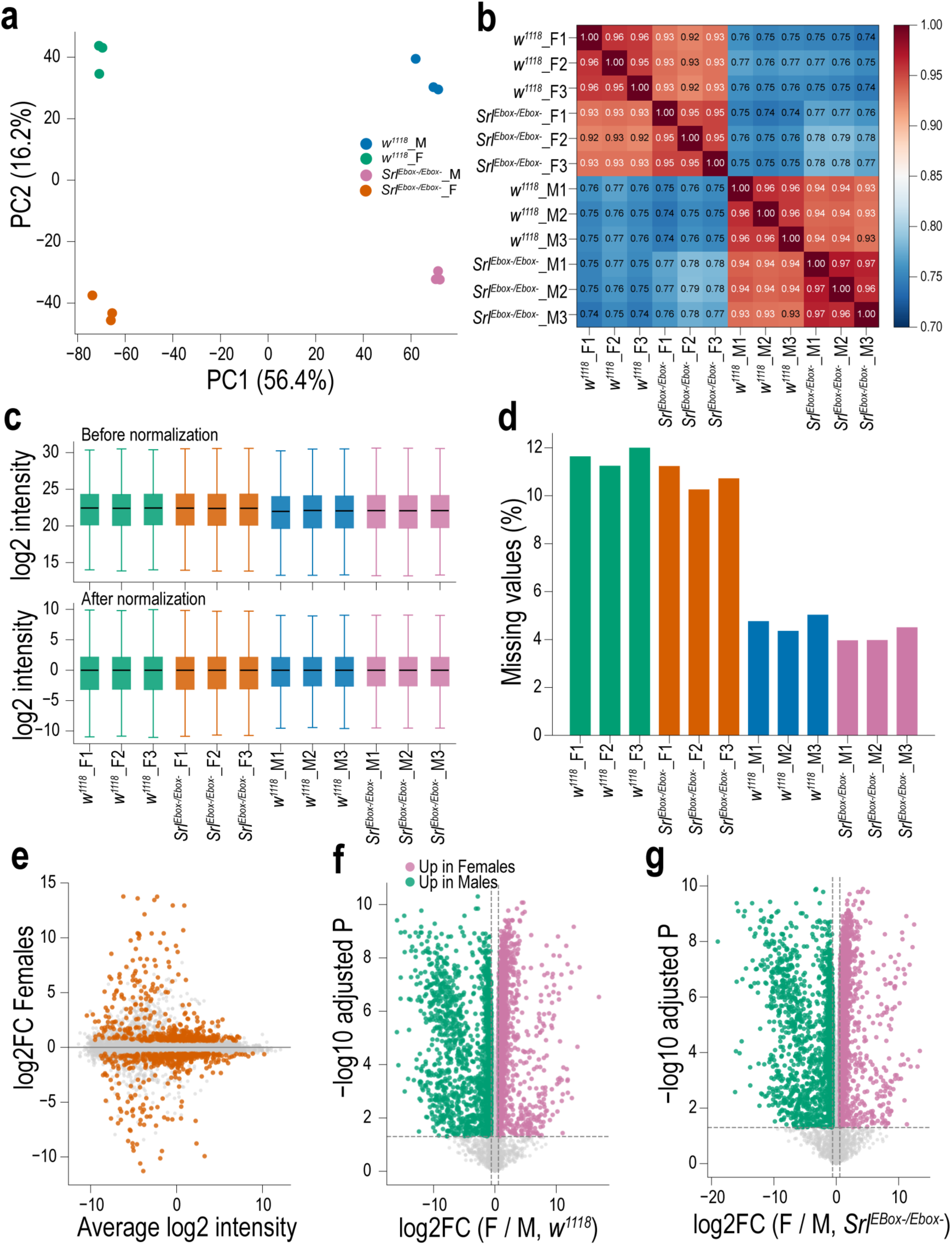
Proteomics quality control and sex-effect reference. (**a**) Principal component analysis of log2 protein-group intensities across the 12 biological samples. PC1 (56.4% of variance) separates females from males; PC2 (16.2%) separates genotypes within each sex. (**b**) Pairwise Pearson correlations of log2 protein-group intensities between biological samples. (**c**) Distributions of log2 protein-group intensities per sample before (top) and after (bottom) median centering. (**d**) Percentage of missing protein-group values per sample. (**e**) MA plot of the female *Srl^Ebox/Ebox−^* vs *w*^1118^ comparison; orange points, significantly differentially abundant proteins. (**f**) Volcano plot of the female vs male comparison in *w*^1118^ control flies (pink, higher in females; green, higher in males), shown as a quality-control reference for the magnitude of sex differences. (**g**) Volcano plot of the female vs male comparison in *Srl^Ebox−/Ebox−^* mutant flies (colors as in f), shown for direct comparison with the *w*^1118^ sex effect in (f). All analyses used n = 3 biological replicates per group with technical replicates median-aggregated; significance thresholds were Benjamini–Hochberg FDR < 0.05 and |log2 fold change| > log2(1.5). M: male; F: female

**Extended Data Fig.2.**
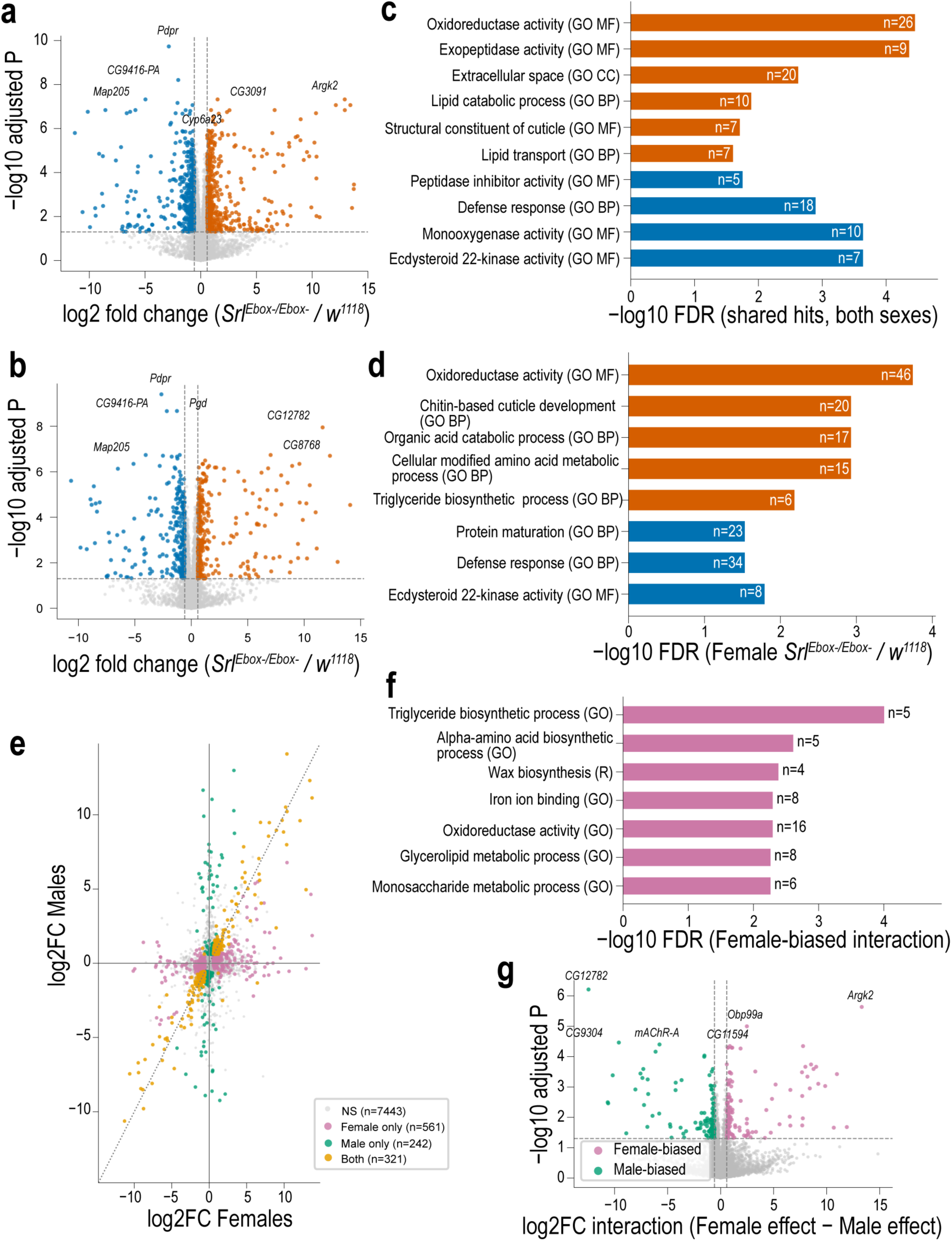
Dedicated pathway analyses of the differentially abundant proteins. (**a, b**) Volcano plots of differential protein abundance between *Srl^Ebox−/Ebox−^* and *w*^1118^ whole flies in females (**a**) and males (**b**) (n = 3 biological replicates per group; technical replicates median-aggregated; limma with DEqMS variance correction). Orange and blue points, significantly increased and decreased proteins (Benjamini–Hochberg FDR < 0.05 and |log2 fold change| > log2(1.5)); dashed lines, significance thresholds; top proteins labeled. (**c, d**) Gene Ontology over-representation analysis of the shared hits (**c**) (the 321 proteins significantly differentially abundant in both sexes), split by direction (orange, increased; blue, decreased) and of proteins significantly increased (orange) or decreased (blue) in *Srl^Ebox−/Ebox−^* vs *w*^1118^ female flies (**d**). Selected non-redundant terms across GO Biological Process (BP), Molecular Function (MF) and Cellular Component (CC) are shown. Bars, −log10 FDR; n, number of proteins per term. (**e**) Scatter plot of female versus male log2 fold changes (*Srl^Ebox−/Ebox−^* vs *w*^1118^) for all tested proteins, colored by significance class (both sexes, female only, male only, or not significant [NS]); dotted line, identity. (**f**) Over-representation analysis of proteins whose response to the *Srl^Ebox−/Ebox−^* mutation differs significantly between sexes (genotype × sex interaction); shown are pathways enriched among the female-biased proteins, i.e. proteins with a stronger mutant effect in females than in males (dedicated per-database ORA against GO, Reactome and KEGG; redundant terms removed, most significant representative per term cluster shown). Bars, −log10 FDR; n, number of interaction proteins per set. (**g**) Volcano plot of the genotype × sex interaction contrast (pink, female-biased; green, male-biased); dashed lines, significance thresholds; top proteins labeled. Thresholds as in a and b.

**Extended Data Fig. 3.**
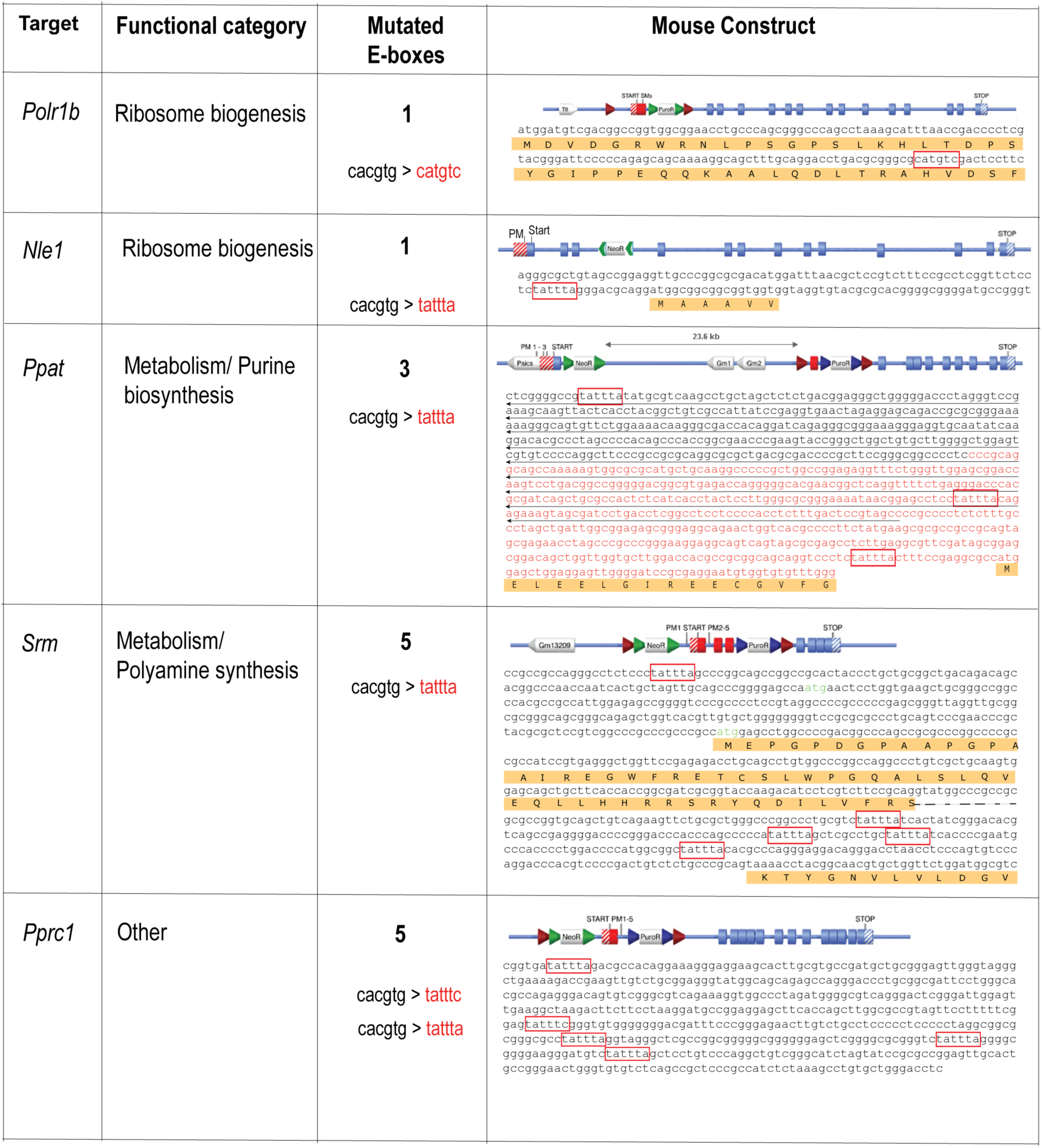
Overview of mouse E-box mutant strains. Mutated E-boxes are indicated by red rectangles, and the translated coding regions are highlighted in yellow. The *Ppat* gene is located in close proximity to the *Paics* gene, with *Ppat* and *Paics* sequences shown in red and black, respectively.

**Extended Data Fig. 4.**
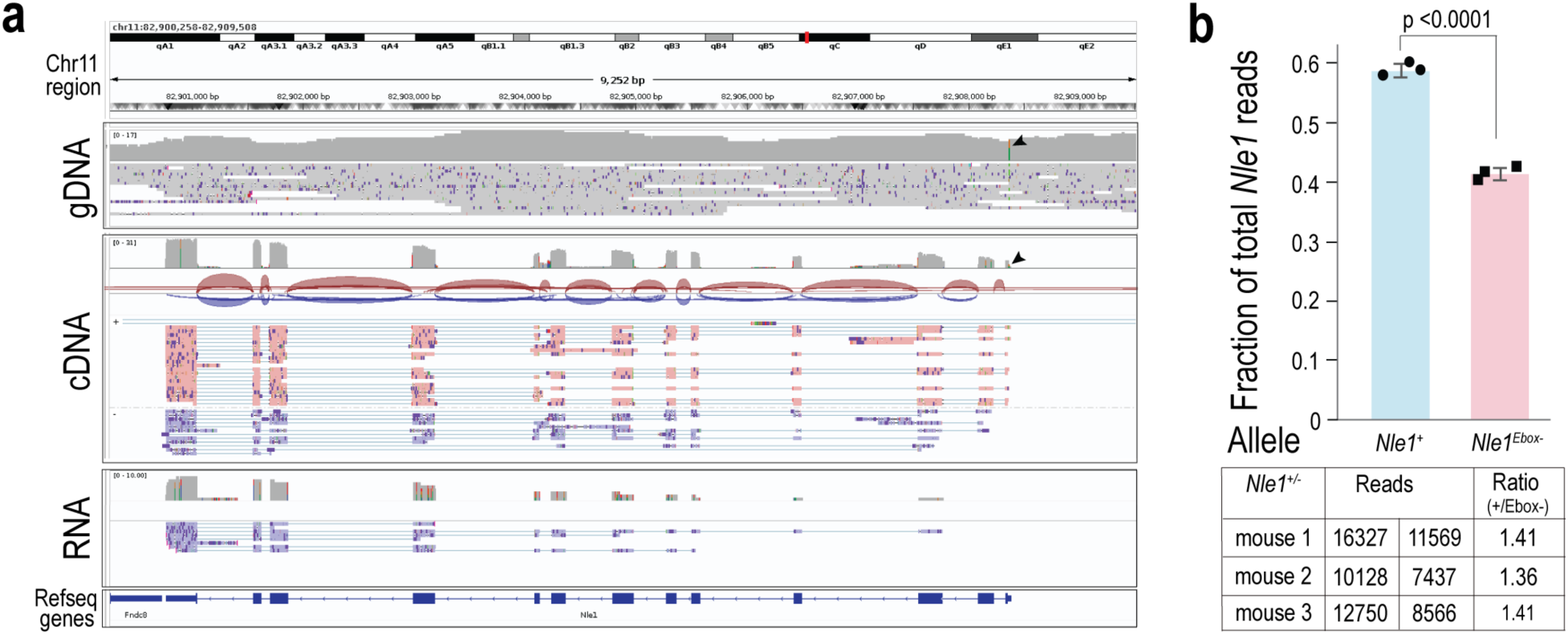
Characterization of the *Nle1^Ebox−^* allele. (**a**) Long read sequencing of *Nle1^Ebox−/+^* mouse. Top panel: genomic DNA showing heterozygous E-box mutation (arrow) and intronic cloning artifact on the same chromosome. Bottom panel: cDNA and RNA sequencing showing expected splicing pattern and expression from both alleles (WT and *Nle1^Ebox−^*). (**b**) Reduced levels of *Nle1* transcript are expressed from the *Nle1^Ebox−^* allele compared with the wild-type allele, as determined by NGS analysis of an *Nle1*-specific cDNA library.

**Extended Data Table 3:**
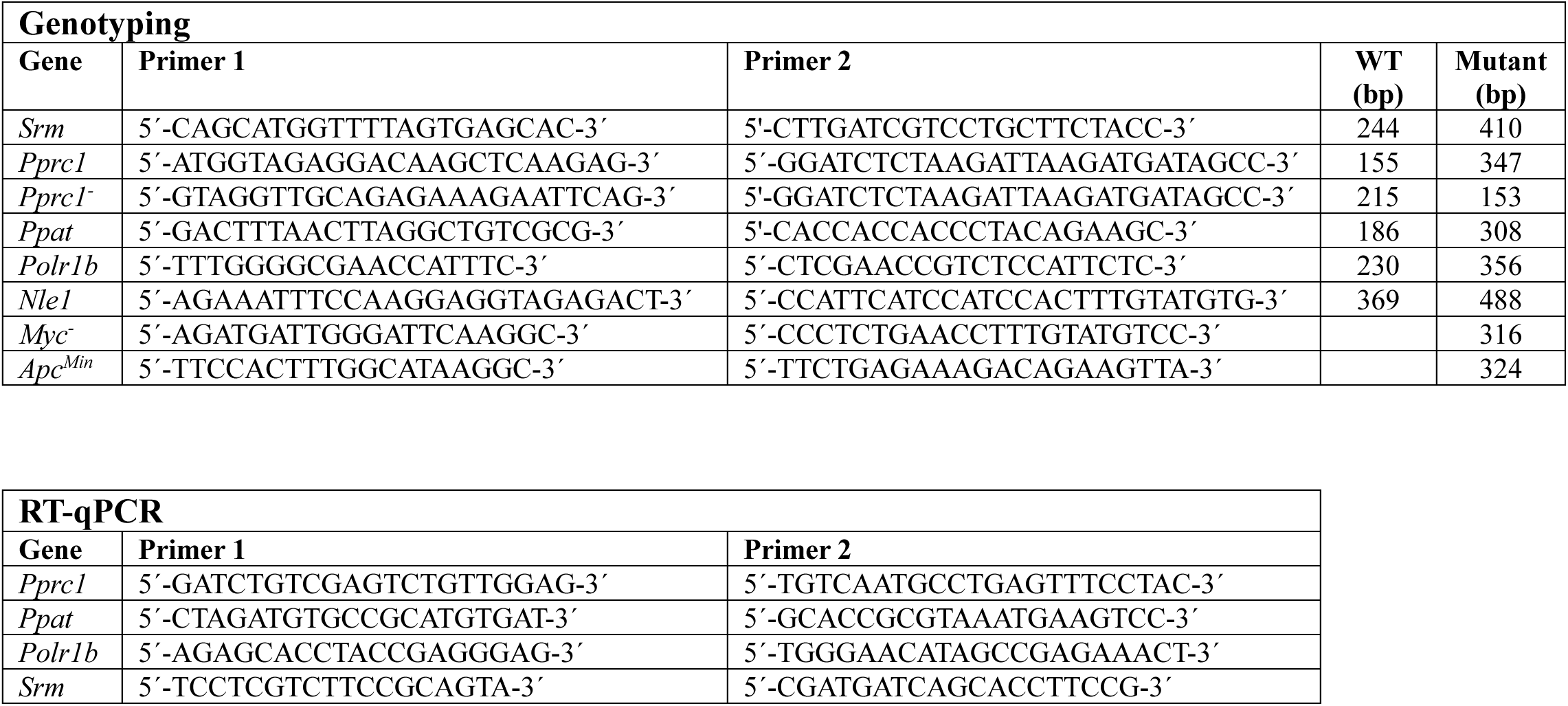
Primers used for mouse genotyping and RT-qPCR.

## References

1 van Riggelen, J., Yetil, A. & Felsher, D. W. MYC as a regulator of ribosome biogenesis and protein synthesis. Nat Rev Cancer 10, 301–309, doi:10.1038/nrc2819 (2010).

2 Soucek, L. & Evan, G. I. The ups and downs of Myc biology. Curr Opin Genet Dev 20, 91–95, doi:10.1016/j.gde.2009.11.001 (2010).

3 Dang, C. V. MYC on the path to cancer. Cell 149, 22–35, doi:10.1016/j.cell.2012.03.003 (2012).

4 Llombart, V. & Mansour, M. R. Therapeutic targeting of “undruggable” MYC. EBioMedicine 75, 103756, doi:10.1016/j.ebiom.2021.103756 (2022).

5 Whitfield, J. R. & Soucek, L. MYC in cancer: from undruggable target to clinical trials. Nat Rev Drug Discov 24, 445–457, doi:10.1038/s41573-025-01143-2 (2025).

6 Dave, K. et al. Mice deficient of Myc super-enhancer region reveal differential control mechanism between normal and pathological growth. Elife 6, doi:10.7554/eLife.23382 (2017).

7 Sur, I. K. et al. Mice lacking a Myc enhancer that includes human SNP rs6983267 are resistant to intestinal tumors. Science 338, 1360–1363, doi:10.1126/science.1228606 (2012).

8 Sodir, N. M. et al. Reversible Myc hypomorphism identifies a key Myc-dependency in early cancer evolution. Nat Commun 13, 6782, doi:10.1038/s41467-022-34079-x (2022).

9 Athineos, D. & Sansom, O. J. Myc heterozygosity attenuates the phenotypes of APC deficiency in the small intestine. Oncogene 29, 2585–2590, doi:10.1038/onc.2010.5 (2010).

10 Soucek, L., Nasi, S. & Evan, G. I. Omomyc expression in skin prevents Myc-induced papillomatosis. Cell Death Differ 11, 1038–1045, doi:10.1038/sj.cdd.4401443 (2004).

11 Soucek, L. et al. Modelling Myc inhibition as a cancer therapy. Nature 455, 679–683, doi:10.1038/nature07260 (2008).

12 Masso-Valles, D. et al. MYC Inhibition Halts Metastatic Breast Cancer Progression by Blocking Growth, Invasion, and Seeding. Cancer Res Commun 2, 110–130, doi:10.1158/2767-9764.CRC-21-0103 (2022).

13 Lancho, O. & Herranz, D. The MYC Enhancer-ome: Long-Range Transcriptional Regulation of MYC in Cancer. Trends Cancer 4, 810–822, doi:10.1016/j.trecan.2018.10.003 (2018).

14 Kauko, O. et al. Diverse oncogenes use common mechanisms to drive growth of major forms of human cancer. Sci Adv 11, eadt1798, doi:10.1126/sciadv.adt1798 (2025).

15 Zielke, N., Vaharautio, A., Liu, J., Kivioja, T. & Taipale, J. Upregulation of ribosome biogenesis via canonical E-boxes is required for Myc-driven proliferation. Dev Cell 57, 1024–1036 e1025, doi:10.1016/j.devcel.2022.03.018 (2022).

16 Mukherjee, S. & Duttaroy, A. Spargel/dPGC-1 is a new downstream effector in the insulin-TOR signaling pathway in Drosophila. Genetics 195, 433–441, doi:10.1534/genetics.113.154583 (2013).

17 Roy, S. D., Nagarajan, S., Jalal, M. S., Basar, M. A. & Duttaroy, A. New mutant alleles for Spargel/dPGC-1 highlights the function of Spargel RRM domain in oogenesis and expands the role of Spargel in embryogenesis and intracellular transport. G3 (Bethesda) 13, doi:10.1093/g3journal/jkad142 (2023).

18 Tiefenbock, S. K., Baltzer, C., Egli, N. A. & Frei, C. The Drosophila PGC-1 homologue Spargel coordinates mitochondrial activity to insulin signalling. EMBO J 29, 171–183, doi:10.1038/emboj.2009.330 (2010).

19 Tatar, M. et al. A mutant Drosophila insulin receptor homolog that extends life-span and impairs neuroendocrine function. Science 292, 107–110, doi:10.1126/science.1057987 (2001).

20 Montagne, J. et al. Drosophila S6 kinase: a regulator of cell size. Science 285, 2126–2129, doi:10.1126/science.285.5436.2126 (1999).

21 Johnston, L. A., Prober, D. A., Edgar, B. A., Eisenman, R. N. & Gallant, P. Drosophila myc regulates cellular growth during development. Cell 98, 779–790, doi:10.1016/s0092-8674(00)81512-3 (1999).

22 Bohni, R. et al. Autonomous control of cell and organ size by CHICO, a Drosophila homolog of vertebrate IRS1-4. Cell 97, 865–875, doi:10.1016/s0092-8674(00)80799-0 (1999).

23 Oldham, S., Montagne, J., Radimerski, T., Thomas, G. & Hafen, E. Genetic and biochemical characterization of dTOR, the Drosophila homolog of the target of rapamycin. Genes Dev 14, 2689–2694, doi:10.1101/gad.845700 (2000).

24 Sur, I. et al. Shared requirement for MYC upstream super-enhancer region in tissue regeneration and cancer. Life Sci Alliance 8, doi:10.26508/lsa.202403090 (2025).

25 Sansom, O. J. et al. Myc deletion rescues Apc deficiency in the small intestine. Nature 446, 676–679, doi:10.1038/nature05674 (2007).

26 Yekkala, K. & Baudino, T. A. Inhibition of intestinal polyposis with reduced angiogenesis in ApcMin/+ mice due to decreases in c-Myc expression. Mol Cancer Res 5, 1296–1303, doi:10.1158/1541-7786.MCR-07-0232 (2007).

27 Scarpulla, R. C. Metabolic control of mitochondrial biogenesis through the PGC-1 family regulatory network. Biochim Biophys Acta 1813, 1269–1278, doi:10.1016/j.bbamcr.2010.09.019 (2011).

28 Rera, M. et al. Modulation of longevity and tissue homeostasis by the Drosophila PGC-1 homolog. Cell Metab 14, 623–634, doi:10.1016/j.cmet.2011.09.013 (2011).

29 Villena, J. A. New insights into PGC-1 coactivators: redefining their role in the regulation of mitochondrial function and beyond. FEBS J 282, 647–672, doi:10.1111/febs.13175 (2015).

30 Wilkins, J. A. & Sansom, O. J. C-Myc is a critical mediator of the phenotypes of Apc loss in the intestine. Cancer Res 68, 4963–4966, doi:10.1158/0008-5472.CAN-07-5558 (2008).

31 Arafeh, R., Shibue, T., Dempster, J. M., Hahn, W. C. & Vazquez, F. The present and future of the Cancer Dependency Map. Nat Rev Cancer 25, 59–73, doi:10.1038/s41568-024-00763-x (2025).

32 Scarpulla, R. C. Nuclear control of respiratory chain expression by nuclear respiratory factors and PGC-1-related coactivator. Ann N Y Acad Sci 1147, 321–334, doi:10.1196/annals.1427.006 (2008).

33 Hofmann, J. W. et al. Reduced expression of MYC increases longevity and enhances healthspan. Cell 160, 477–488, doi:10.1016/j.cell.2014.12.016 (2015).

34 Haeussler, M. et al. Evaluation of off-target and on-target scoring algorithms and integration into the guide RNA selection tool CRISPOR. Genome Biol 17, 148, doi:10.1186/s13059-016-1012-2 (2016).

35 Port, F., Chen, H. M., Lee, T. & Bullock, S. L. Optimized CRISPR/Cas tools for efficient germline and somatic genome engineering in Drosophila. Proc Natl Acad Sci U S A 111, E2967–2976, doi:10.1073/pnas.1405500111 (2014).

36 Beumer, K. J. et al. Comparing zinc finger nucleases and transcription activator-like effector nucleases for gene targeting in Drosophila. G3 (Bethesda) 3, 1717–1725, doi:10.1534/g3.113.007260 (2013).

37 McGuire, S. E., Mao, Z. & Davis, R. L. Spatiotemporal gene expression targeting with the TARGET and gene-switch systems in Drosophila. Sci STKE 2004, pl6, doi:10.1126/stke.2202004pl6 (2004).

38 Afenteva, D. et al. Multi-omics analysis reveals the attenuation of the interferon pathway as a driver of chemo-refractory ovarian cancer. Cell Rep Med 6, 102316, doi:10.1016/j.xcrm.2025.102316 (2025).

39 Lopez, R., Regier, J., Cole, M. B., Jordan, M. I. & Yosef, N. Deep generative modeling for single-cell transcriptomics. Nat Methods 15, 1053–1058, doi:10.1038/s41592-018-0229-2 (2018).

